# Altered temporal organization of resting-state co-activation patterns in the congenitally and late-onset blindness

**DOI:** 10.64898/2026.12.17.775021

**Authors:** Chengwen Liu, Ziyan Hao, Bo Feng, Weifeng Ouyang, Yuxin Han, Jie Chen

## Abstract

**Background:** Visual deprivation at different developmental stages is associated with brain plasticity, yet its relationship with the spatiotemporal dynamics of intrinsic functional networks remains incompletely understood. This study investigated shared and distinct alternations in brain network dynamics associated with congenital and late-onset blindness.

**Methods:** Resting-state functional magnetic resonance imaging data were obtained from 43 sighted controls (SCs), 24 congenitally (CB) and 29 late-onset (LB) totally blind individuals. Co-activation pattern (CAP) analysis identified six distinct, recurring whole brain network states, the corresponding temporal metrics were compared across groups and examined in relation to blind-related characteristics.

**Results:** Both blind groups exhibited reduced occurrence and persistence of frontoparietal network (FPN) state and a distributed network state involving somatosensory, visual, limbic and attention-related regions. Reductions in FPN state dynamics were more pronounced in the CB than LB individuals. Conversely, both blind groups showed increased occurrence, entry frequency, and resilience of a visual network state, with its elevated temporal dominance positively associated with blindness duration in LB individuals.

**Conclusions:** These findings revealed altered intrinsic dynamics of executive-control related and multisensory integration brain functional networks following visual deprivation. The differential FPN dynamics between CB and LB highlight the potential importance of early visual experience in shaping temporal organization of higher-order brain networks. Furthermore, the enhanced, blindness duration-linked temporal dynamics of the visual networks may reflect experience-dependent plasticity and potentially adaptive changes associated with prolonged visual deprivation. Together, these findings provide insights into the brain network plasticity associated with visual deprivation at different developmental stages.

## Introduction

Visual deprivation at different developmental stage provides a unique natural model for exploring the plasticity and structural-functional architecture of the human brain. During early sensitive developmental period, the visual experience exerts strong effects on the formation of the structural and functional organization of the developing brain (Lewis & Maurer, 2009; Wattam-Bell et al., 2010). Congenitally blind (CB) and late-onset blind (LB) individuals, who lost their sight before and after the critical sensitive period, the following neural plasticity of brain especially the visual cortex can progressively develop dissimilarly. Anatomically, the pronounced and different degeneration and connectivity particularly within occipital cortex were present in the CB and LB individuals(Hasson et al., 2016; Jiao et al., 2023; Paré et al., 2023). These findings suggest that the timing of visual deprivation may be an important factor associated with differences in brain organization. However, how congenital and late-onset blindness differently modulated on functional network organization remain largely unknown.

Accumulating evidences from functional magnetic imaging (fMRI), including resting-state fMRI, have revealed the widespread alterations in visual cortical activity and its interactions with intrinsic large-scale brain networks following visual deprivation (Bauer et al., 2017; Bock & Fine, 2014; Kupers & Ptito, 2014)). In particular, numerous studies have demonstrated the recruitment of occipital regions(compensatory overactivation or enhanced connectivity) during nonvisual sensory processing and higher-order cognitive tasks in blind individuals, providing evidence consistent with cross-modal plasticity (Abboud & Cohen, 2019; Bedny et al., 2011; Duymuş et al., 2024). Resting-state functional connectivity (RSFC) studies investigated brain reorganization of functional network in blind, further identified increased FC density within visual regions, with some alterations associated with blindness duration in LB(Hu et al., 2022; Qin et al., 2015; Röder et al., 2021; Zhou et al., 2019). Conversely, reduced FC between visual regions and other sensory systems, including sensorimotor network (SMN), has been reported in both CB and LB individuals (Burton et al., 2014; Y. Liu et al., 2007; Tian et al., 2026). Altered connectivity between the occipital cortex and higher-order networks, has also been observed and showed association with age of blindness onset(Deen et al., 2015; Kanjlia et al., 2016; L. Liu et al., 2017; Wen et al., 2018). In addition, reduced activation and FC within the frontoparietal network (FPN) were been reported in blind (Duymuş et al., 2024; Hu et al., 2022). Although widespread alterations in sensory and higher-order network organization have been documented following visual deprivation, conventional RSFC primarily characterizes functional relationships averaged over the scanning period, and thus provide limited insights into the temporal dynamic configurations of brain networks in blindness across different deprivation periods (Karahanoğlu & Van De Ville, 2017).

Growing evidence indicates that inherently dynamic nature of human brain activity, with large-scale functional networks exhibiting transient and recurrent configurations that continuously emerge, dissolve, and reconfigure over short time scales (Calhoun et al., 2014). However, conventional mean functional connectivity averaged spontaneous brain activity over entire scanning period and therefor potentially obscure transient neuronal events and dynamic state transitions of brain configurations, which could provide critical insights into dynamic brain network plasticity associated with blindness, particularly the deprivation-onset effects on temporal reorganization of brain functional network (Bolton, Morgenroth, et al., 2020; Lurie et al., 2020). Among dynamic functional network(dFN) methods, Co-activation Pattern (CAP) analysis provides an established framework for characterizing transient brain states by identifying recurring spatial patterns of strong interregional co-activation across brain with clustering algorithm and at frame-wise level(X. Liu & Duyn, 2013; Preti et al., 2017). Unlike widely used dFN approach that relying on cleaving data into arbitrary sliding windows, CAP analyses avoid the common unaddressed confounds related to sampling variability (Chen et al., 2015; Laumann et al., 2017). By examining spatial and temporal properties of recurring whole-brain network states (CAP state), CAP analysis provide fine-grained insights into the temporal organization of resting-state brain network configurations (X. Liu et al., 2018).

Previous studies using various dFN approaches have reported increased temporal dynamics of visual and temporo-occipital network state in blind individuals (Pedersini et al., 2024b; Pelland et al., 2017), enhanced dynamic occipito-frontal coupling in CB (Pedersini et al., 2024a), and reduced temporal variability of activity of visual regions among LB(X. Huang et al., 2020; Ji et al., 2023). Moreover, previous CAP studies have identified altered spatiotemporal dynamics of resting-state networks associated with neurodevelopmental and psychiatric disorders, as well as individual’s cognition performance (Marshall et al., 2020; Weber et al., 2024; Zhang et al., 2024). CAP-derived temporal metrics, including occurrence, entry frequency and persistence of network states, have been related to variations in cognitive states and stimuli events (Lee et al., 2024; Li et al., 2024; Luo et al., 2023; Zhang et al., 2024). Nevertheless, although previous dFN studies have revealed blindness-related alternation in brain dynamics, systematic comparisons of the temporal organization of recurring whole-brain states between CB and LB individuals remain limited. Therefore, directly comparing CB, LB, and sighted individuals within frame-wise level whole-brain state framework may help clarify the shared and distinct alternations in brain dynamics associated with different histories of visual experience. Furthermore, it may provide new insights into the neural basis of dynamic brain plasticity associated with visual deprivation at different developmental stages.

In the present study, we acquired resting-state fMRI data from congenitally (CB) and 29 late-onset (LB) totally blind individuals, matched fully sighted controls (SCs). Then whole brain CAP analysis was employed to extract the recurring co-activation states (CAP), and derived dynamic CAP metrics like occurrence fraction, entry frequency and resilience were analyzed among group. We further examined association between temporal metrics of whole brain CAP states and the blindness-related characteristics, particularly blindness duration in LB individuals. We hypothesized that: (1) Both CB and LB would exhibit altered temporal organization of brain functional network, particularly those involving visual and higher-order networks. (2) LB individuals would show distinct temporal dynamics of certain network states as the late-onset of visual deprivation. (3) The temporal characteristics of visual network-reflected state would be associated with blindness duration in LB.

## Methods and materials

### Subjects

A group of 26 congenitally blind participants (6 females, range 16–49 years old), and a group of 32 late-onset blind participants (10 females, 16–47 years old) were recruited to participant in the study. None of the congenitally blind subjects had ever had functional vision allowing for pattern recognition or visually guided behavior. In contrast, all subjects in the late-onset blind group had experienced normal functional vision (mean age at blindness onset ± SD = 14.4 ± 8.6 years). At the time of testing, all blind subjects were totally blind and had no pattern vision. Forty-three gender- and age-matched healthy sighted controls were recruited by advertisement. All participants were free of any neurological or psychiatric disorders and had normal brain MR scans (assessed from structural images by an experienced neuroradiologist), they were Han ancestry and right-handed. All the procedure of the study was approved by the Ethics committee of Hunan Normal University, China. experiments were undertaken with the understanding and consent of each participant.

### Image acquisitions and preprocessing

Imaging data were acquired in a 3.0 T Magnetom Prisma scanner (Siemens Healthineers, Erlangen, Germany) with a 32-channel head coil. During MRI scanning, participants wore ear plugs to abate noise and were fitted with foam pads to prevent head motion. All patients were instructed to lie in a supine position with their eyes closed without falling asleep, to remain still and think of nothing in particular. Blood-oxygen-level-dependent (BOLD) functional images were acquired using single-shot gradient echo-echo planar (EPI) imaging sequence, the acquisition parameters were: repetition time/echo time = 2000/ 29 ms, slice thickness = 1.5 mm, field of view = 192 mm × 192 mm, matrix = 128 × 128, flip angle = 80°, voxel size=1.5 × 1.5 × 1.5 mm^3^ and 88 slices, total time of resting acquisition was 8 min, and 240 volumes were collected. High resolution and three-dimensional anatomical images were acquired with a T1 weighted magnetization-prepared rapid gradient echo sequence (MPRAGE). The image acquisition parameters were: 224 contiguous sagittal slices, repetition time = 2200 ms, echo time = 3.18 ms, inversion time = 900ms, flip angle = 8°, matrix = 228× 228, slice thickness = 0.8 mm, field of view = 230 mm × 230 mm, no gap, and image voxel size of 0.8 × 0.8 × 0.8 mm^3^.

Resting-state fMRI data were preprocessed using FSL and AFNI (Cox, 1996). The first five EPI volumes were discarded to allow the MRI signal to reach equilibrium. The slicing time was corrected and the data were despiked using the 3dTshift and AFNI 3dDespike programs, respectively. Functional data were motion corrected and participant who display excessive head motion (translation > 2mm or rotation > 2°) were excluded (2 CB, 3 AB), the six affine motion parameters were saved for further CAP analysis for scrubbing of frames, volume-level frame displacement (FD) of head-motion were calculated (Power et al., 2012)and showed no differences among three groups (see Table1). Structural image of each subject was co-registered to the mean functional image, and then gray matter, white matter, and cerebrospinal fluid (CSF) were then segmented using the FreeSurfer’s automated procedure. Drifts (linear and quadratic trends), Friston 24-motion parameters (Friston et al., 1996), and mean signals extracted from the white matter and CSF were regressed out as nuisance variables. Given the lack of a clear consensus on global signal regression (GSR) (Murphy & Fox, 2017), and non-significant differences between dynamic FC patterns examined with and without GSR (Z. Huang et al., 2020)), no GSR was carried out. The structural and functional images were non-linear spatially normalized into standard Montreal Neurological Institute (MNI) space. Spatial smoothing of the functional data was completed with a 6-mm full width at half maximum Gaussian curve. Finally, band-pass filtering (0.01–0.1 Hz) was performed to isolate low-frequency fluctuations that characterize resting-state BOLD signal (Damoiseaux et al., 2006). A total of 24 CB subjects, 29 LB subjects, 43 SCs were included in the final analysis.

### Resting-state co-activation pattern analysis

The preprocessed resting-state data from all participants were fed into the CAP analysis pipeline while masked using template gray matter mask and temporally normalized, the pipeline was implemented using the TbCAPs toolbox in MATLAB (version R2018a; Mathworks, Natick, MA, USA)(Bolton, Tuleasca, et al., 2020)(Bolton, Tuleasca, et al., 2020). CAP analysis is a data-driven analytic technique that employs a *k*-means clustering algorithm to classify BOLD images into recurring states of relative co-activation across the brain and conducted on voxel-wise level, based on their spatial distributions and magnitudes of activation at each volume and location. The seed-free approach was chosen because it enables the detection of nuanced spontaneous simultaneously co-activated states among whole-brain voxels without the predefinition of a priori region (Janes et al., 2020; X. Liu et al., 2018). Frames with excessive framewise displacement value (translation >0.5 mm or rotation >0.5 rad) were excluded from the analysis (in total, <1 % of all frames were scrubbed). Through *k*-means clustering, each retained frame was assigned to an extracted cluster based on spatial similarity. A CAP (network state) was defined as the arithmetic mean all frames attributed to the same cluster.

Consensus clustering algorithm was performed to determine the optimal number of clusters (*K*) of *k*-means clustering (Monti et al., 2003), which has been used to select *K* in the generation of large-scale functional brain networks (Zöller et al., 2019). The optimal cluster number was one for which the proportion of ambiguously clustered pairs (PAC) is minimized, after run *k*-means clustering across 20 folds with clustering number ranging from 2 to 12 using a randomly selected subsample of 80 % of all participants data. The relatively reliable clustering number is that actual PAC lower have higher positive difference relative to fitted global exponentially PAC value (Șenbabaoğlu et al., 2014). Solutions with six clusters were selected which reflecting such whole brain co-activation patterns showed optimum stability and reproducibility (Supplementary, Fig. S1). Accordingly, six reproducible brain network states were clustered and identified by running *k*-means clustering 20 times. All network states are z-score normalized to show patterns of activation or deactivation relative to the within-state average.

For each network states, informative subject-specific quantitative metrics were derived to assess brain network dynamics: (1) *Occurrence fraction*, representing *network dominance* during the resting scan, is percentage rate of retained frames assigned to a specific network state.; (2) *Entry frequency*, the number of times entered a particular CAP state; and (3)*Resilience,* represent the persistence probability of remaining in the same CAP state from time t to t+1, describing how lasting a given state is(Chen et al., 2015).

### Statistical analysis

All statistical analyses were conducted in MATLAB (The MathWorks, Natick, USA). Groups differences in the demographic and blind characteristics were examined using chi-square test for categorical variables (e.g., sex). Blind characteristics of onset and duration were compared between the CB and LB groups using two-sample t-tests. Age and mean FD, were assess across three groups using one-way analysis of variance (ANOVA) and followed by post hoc two sample t-tests, with false discovery rate (FDR) correction. The statistically significant was set p < 0.05.

To determine possible group-level differences in dynamic CAP metrics (occurrence fraction, entry frequency, and resilience), one-way analyses of covariance (ANCOVAs) were performed with age, sex, and mean FD as covariates, the significance threshold was set at a False Discovery Rate (FDR) correction of p < 0.05. Further post-hoc pairwise comparisons were then performed using two-sample t-tests on CAP metrics that showing significant group effects in ANCOVA, and the same covariates were included. FDR-corrected for three times planned comparisons was used for multiple comparison, with corrected p < 0.05 deemed statistically significant. Due to the small sample size in each group, effect size (Cohen’s *d*) was calculated to reveal group differences in dynamic CAP properties.

To explore putative associations between blind characteristics (blind onset and duration) and CAP metrics that significantly differed among groups, partial correlation analyses controlling for age, sex, and mean FD were conducted separately for each group. The FDR correction was again applied to account for multiple testing, with significance defined as p < 0.05 (FDR-corrected).

## Results

### Cohort characteristics

Forty-three SCs (female: 14, aged from 18-36), 24 participants of CB (female: 5, aged from 16-49), 29 participants of LB (female: 9, aged from 16-47) were included in the final analyses. Demographic and blind characteristics of the participants are summarized in Table 1. There were no significant differences among the three groups in terms of sex or age. As expected, blind onset was higher in the LB group than in the CB (*t* =87.16, *df* = 51, *p* < .001). Similarly, blind duration was higher in the CB group than in the LB (*t* =134.8, *df* = 51, *p* < .001). Mean framewise displacement showed no group differences (*F*_(2,93)_ = 2.91, *p* = 0.06).

**Table 1.** Participants demographics and blinds information.

| Variables | SCs | CB | LB | Statistical | p |
|---|---|---|---|---|---|
| Number of subjects | 43 | 24 | 29 | N.A | N.A |
| Sex (female/male) | 14/29 | 5/19 | 9/20 | χ2 =1.09 | 0.58 |
| Age (years) | 26.21 ± 5.18 | 27.71 ± 8.06 | 30.10 ± 8.69 | F<sub>(2,93)</sub> = 2.49 | 0.09 |
| Blind Onset | N.A. | 0 ± 0 | 14.40 ± 8.59 | t<sub>(51)</sub> = 8.05 | <.001 |
| Blind Duration (years) | N.A. | 27.71 ± 8.06 | 15.71 ± 9.69 | t<sub>(51)</sub> = 4.74 | <.001 |
| Mean FD | 0.11 ± 0.05 | 0.08 ± 0.03 | 0.09 ± 0.05 | F<sub>(2,93)</sub> = 2.91 | 0.06 |

Notes: SCs, sighted controls; CB, congenitally blind subjects; LB, late-onset blind subjects; FD, framewise displacement; *t*<sub>(*df*)</sub>, between-group *t*-statistic and degrees of freedom; *F*<sub>(*dfn*, *dfd*)</sub>, one-way ANOVA with degrees of freedom numerator and degrees of freedom denominator; *p*, between-group test *p*-value; N.A., not available. The data are presented as mean ± standard deviation.

### Co-activation patterns

Six discrete, most frequently recurring spontaneous brain network states were identified through cluster analysis (Figure 1). *State 1* exhibited heightened co-activation mainly in typical regions of the default mode network (DMN), including the posterior cingulate cortex, precuneus, medial prefrontal cortex, middle temporal gyrus, inferior parietal lobule, angular gyrus. *State 2* was characterized by co-activation of the precentral, postcentral gyri and central sulcus, and anterior visual cortex. *State 3* was comprised of co-activation regions across the dorsolateral prefrontal cortex (dlPFC), posterior parietal cortex, lateral parietal cortex, inferior temporal cortex, and medial superior frontal gyrus, aligning with the frontoparietal network (FPN), also referred to as a cognitive control network. *State 4* was characterized largely by global co-activation across visual and dorsal attention systems, pericentral systems involved in sensorimotor network (SMN), and limbic network involved in emotion regulation(Thomas Yeo et al., 2011). *State 5* was comprised of the medial prefrontal cortex, insular, dorsal lateral prefrontal cortex, inferior parietal cortex, ventral attention systems. *State 6* involved elevated the co-activation mostly in occipital cortex and posterior parietal cortex, ventral temporal cortex, mostly engaged in visual information processing (visual network, VN).

**Figure 1:**
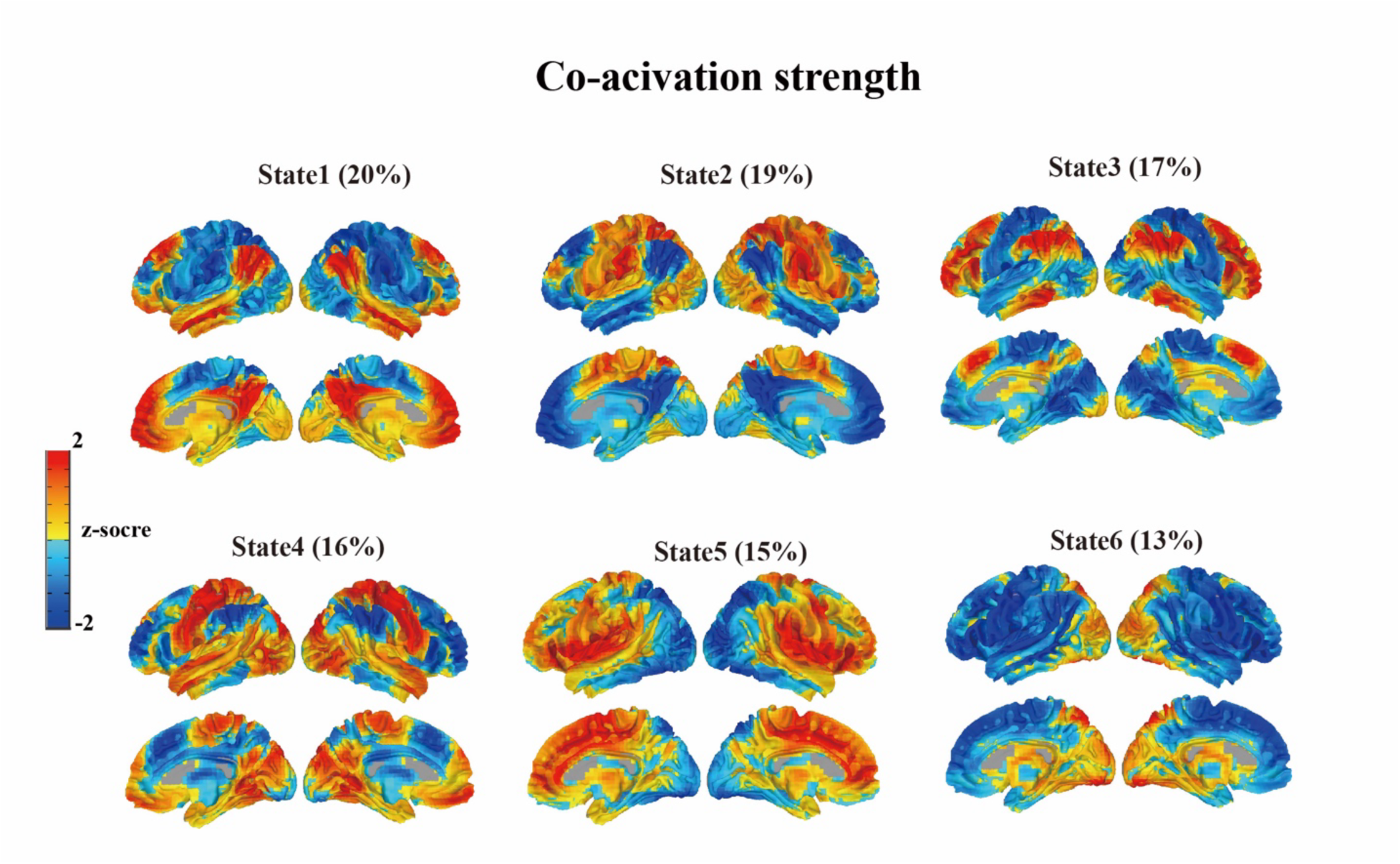
Co-activation analysis identified six resting-state brain network states that recurred across all scan volumes and participants. The percentage represents the average network dominance (occurrence fraction) across all participants. Network states (z-score maps) are normalized to show patterns of activation or deactivation relative to the within-state average (voxel-wise activity level deviate from zero). *State 1* exhibited heightened co-activation mainly in typical regions of the default mode network. *State 2* is comprised of the precentral, postcentral gyri and central sulcus, dorsal occipital cortex. *State 3* mostly aligns with areas of the canonical frontal-parietal network. *State 4* was characterized by co-activation across visual and dorsal attention systems, sensorimotor network and limbic network. *State 5* is comprised of the medial prefrontal cortex, insular, dorsal lateral prefrontal cortex. *State 6* overlaps with areas of visual network that engaged in visual information processing.

### Dynamics Metrics of Co-activation Pattern and Associations with Blind Characteristics

Three dynamic CAP metrics—occurrence fraction, entry frequency, and resilience—were computed for each network state and each participant then analyzed at the group level. Group comparisons revealed statistically significant differences in these metrics for state 3, state 4 and state 6. Subsequent analyses examined their associations with blind characteristics.

All three dynamic metrics of state 3 (mostly involving FPN) differed significantly among groups (*F*_2, 93_ = 11.01, *p* < 0.001; *F*_2,93_ = 4.68, *p* = 0.01; *F*_2,93_ = 8.78, *p* < 0.001, respectively, all FDR-corrected). Post-hoc comparisons revealed that both the CB and LB groups exhibited significantly decreased network dominance than the SC group (CB vs. SC: p_FDR_ < 0.001, Cohen’s *d* = 1.09; LB vs. SC: p_FDR_ = 0.03, Cohen’s *d* = 0.56), as well as significantly reduced resilience (CB vs. SC: p_FDR_ < 0.01, Cohen’s *d* = 0.85; LB vs. SC: p_FDR_ = 0.01, Cohen’s *d* = 0.63). Notably, the occurrence fraction was found lower in CB group compared to LB group (CB vs. LB: p_FDR_ = 0.02, Cohen’s *d* = 0.72). Of note, as for number of entries, it revealed that CB group exhibited a significantly lower entry frequency than both the SC and LB groups (CB vs. SC: p_FDR_ = 0.01, Cohen’s *d* = 0.73; CB vs. LB: p_FDR_ = 0.01, Cohen’s *d* = 0.77) (Fig.2A).

**Figure 2:**
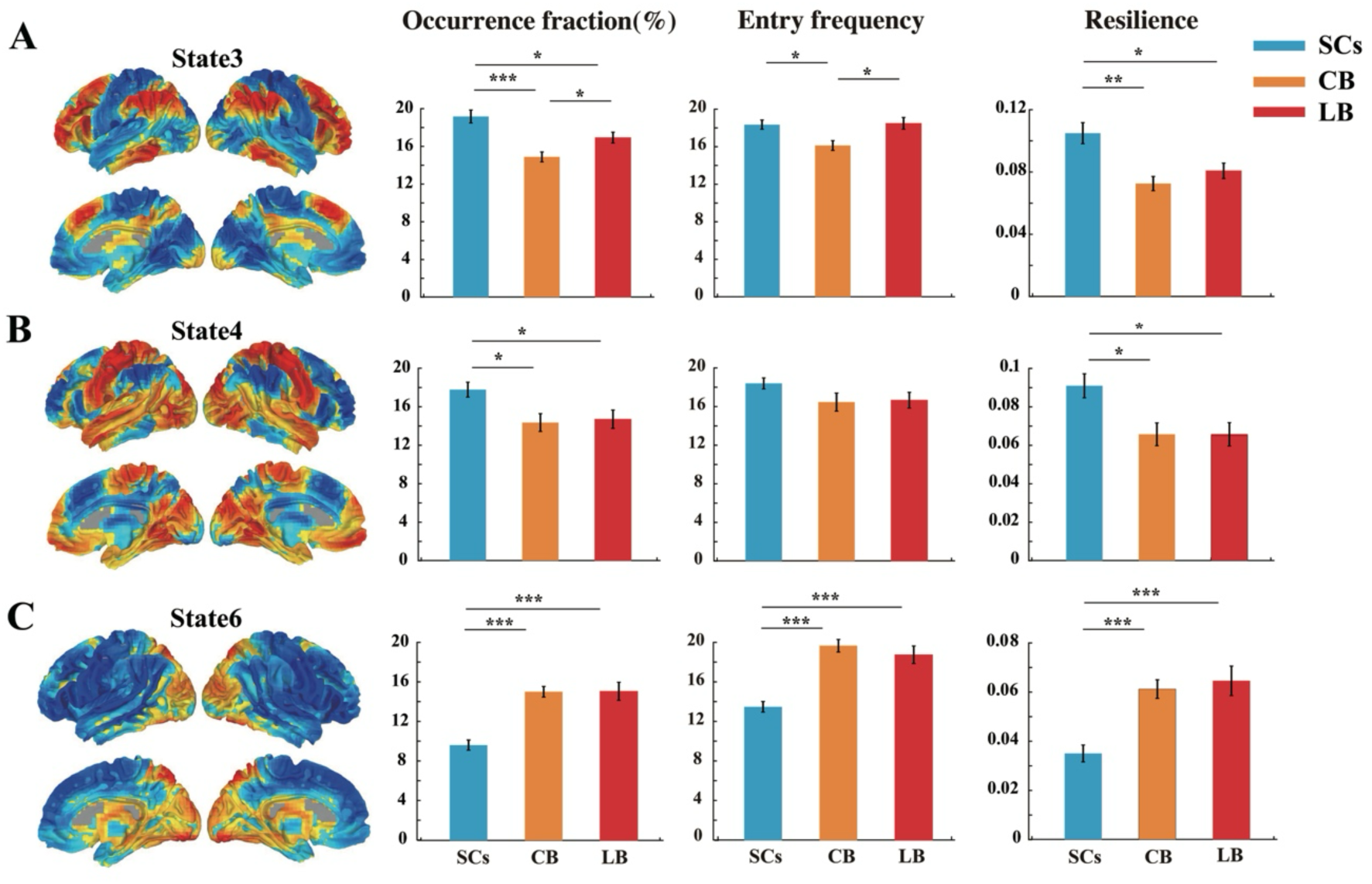
Dynamic metrics difference of state 3, state4 and state6 among SCs, CB and LB groups. (A) Occurrence fraction, entry frequency and resilience of state 3 in three groups. (B) Occurrence fraction, entry frequency and resilience of state 4. (C) Occurrence fraction, entry frequency and resilience of state 6. SCs, sighted controls; CB, congenitally blind subjects; LB, late-onset blind subjects; Error bars indicate standard errors of the means. \**p* < 0.05, \*\**p* < 0.01, \*\*\**p* < 0.001 indicated post t-tests with false discovery rate correction.

The state 4, primary characterized by co-activation of regions within the SMN, limbic, visual and attention systems, demonstrated significant group differences in its dynamic metrics of occurrence fraction, and resilience (*F*_2, 93_ = 4.86, *p* < 0.01; *F*_2,93_ = 6.28, *p* < 0.01, respectively, all FDR-corrected). Post-hoc comparisons revealed that the both blindness groups exhibited a significantly lower occurrence rate than HC (CB vs. SC: *p*_FDR_ = 0.03, Cohen’s *d* = 0.70; LB vs. SC: *p*_FDR_ = 0.03, Cohen’s *d* = 0.60). Similarly, resilience in the both blindness group was reduced relative to the SC groups (CB vs. SC: *p*_FDR_ = 0.01, Cohen’s *d* = 0.68; LB vs. SC: *p*_FDR_ = 0.02, Cohen’s *d* = 0.66) (Fig. 2B).

All occurrence fraction, entry frequency and resilience of state 6 (implicated visual network) differed significantly among groups (*F*_2, 93_ = 22.22, *p* < 0.001; *F*_2,93_ = 21.02, *p* < 0.001; *F*_2,93_ = 13.59, *p* < 0.001, respectively, all FDR-corrected, respectively). Post-hoc analysis showed that both the CB and LB groups exhibited significantly higher network dominance than the SC group (CB vs. SC: *p*_FDR_ < 0.001, Cohen’s *d* = 1.72; LB vs. SC: *p*_FDR_ < 0.001, Cohen’s *d* = 1.34), as well as higher entries number (CB vs. SC: *p*_FDR_ < 0.001, Cohen’s *d* = 1.82; LB vs. SC: *p*_FDR_ < 0.001, Cohen’s *d* = 1.29) and increased resilience (CB vs. SC: *p*_FDR_ < 0.001, Cohen’s *d* = 1.23; LB vs. SC: *p*_FDR_ < 0.001, Cohen’s *d* = 1.10) (Fig. 2C). Partial correlation analysis further indicated that both aberrant occurrence fraction and entry frequency of network state 6 were significantly positively associated with the blind duration in LB individuals (r = 0.43, p = 0.02; r = 0.54, p < 0.01, respectively) (Fig. 3).

**Figure 3:**
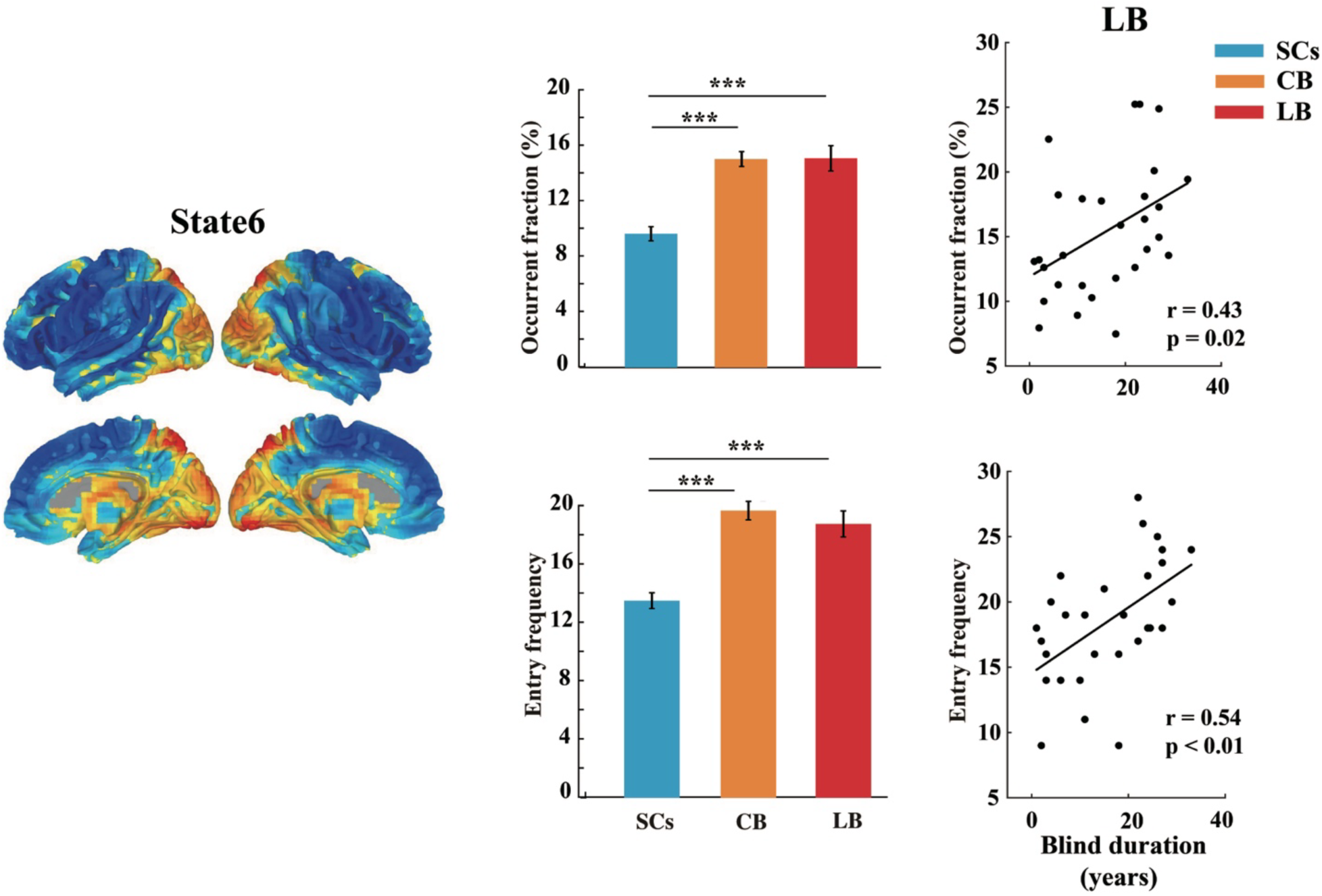
Dynamic metrics differences of state 6 among SCs, CB and LB groups, and correlation with blind durations in LB group. Upper: State6 Occurrence fraction and Correlation with the blind duration in LB groups. Lower: State6 Entry frequency and Correlation with the blind duration in LB groups. SCs, sighted controls; CB, congenitally blind subjects; LB, late-onset blind subjects; The *y*-axis length is 1.5 times that of the *x*-axis length in the correlation plots. Error bars indicate standard errors of the means. Correlation analyses were controlled for sex, age, and mean framewise displacement. \**p* < 0.05, \*\**p* < 0.01, \*\*\**p* < 0.001 indicated post t-tests with false discovery rate correction.

No significant group differences or correlation with blind characteristics were observed for the dynamic metrics of the remaining network states. Comprehensive results for all dynamic CAP metrics and their correlations with blind variables are presented in *Supplementary Fig. S2 and Table S1*.

## Discussion

In the present study, we investigated the spatiotemporal dynamics of resting-state whole-brain functional network in totally blind individuals that lost sight onset congenitally (CB) or at late-onset (LB), and sighted controls (SCs). Using CAP analysis, six distinct transient and reproducible co-activation network states were identified and characterized their temporal organization across groups. Compared with SCs, both CB and LB individuals exhibited reduced dominance and persistence of network state predominantly involving FPN (state 3), as well as a distributed network state that co-activated globally across SMN, limbic network, visual and dorsal attention systems (state 4). Notably, the CB individuals showed lower dominance and entry frequency of FPN-related state than AB subjects. Conversely, the both blind groups showed increased occurrence, number of entries, and resilience of a visual network-related state (state 6), which highlighting possible compensatory mechanisms. Furthermore, enhanced temporal dominances of the visual network-related state were positively correlated with blind duration in LB individuals.

Network state 3 predominantly overlapped with the typical FPN, which has been implicated in higher-order cognitive and executive control functions (Menon & D’Esposito, 2022), for instance involved in top-down control and selective processing of task-relevant stimuli through modulating neural responses in sensory region including visual cortex(Chadick & Gazzaley, 2011; Pagnotta et al., 2024). Previous neuroimaging studies have reported decreased activation and intrinsic FC in key FPN regions in blind individuals (Hu et al., 2022; Kanjlia et al., 2016; Wen et al., 2018), which may reflect attenuation or cognitive off-loading of FPN, and the flexibly recruitment of occipital regions was found incorporated in during higher-order cognitive function in blind individuals (Abboud & Cohen, 2019; Deen et al., 2015; Duymuş et al., 2024). Extending previous findings of static FC alternations in cognitive control systems associated with visual deprivation, our results further demonstrated reduced temporal dominance and persistence of the FPN state in both CB and LB groups at the dynamic frame-wise level. Present study aligns with prior dFN research indicated that lower fractional occupancy of typical higher-order cognitive networks states in blind individuals (Pedersini et al., 2024b; Pelland et al., 2017). These findings further indicated that the altered functional organization of the central executive networks take placed extent to temporal dynamics level in blindness without visual experience.

Notably, the FPN-related state (state 3) showed elevated temporal prominence in LB than in CB individuals, as reflected by higher occurrence fraction and entry frequency in the LB group. This direct comparison suggests the temporal organization of FPN state may differ according to the timing of visual deprivation was before or after the sensitive period. It had been proposed that the structural and functional organization of the frontoparietal systems undergo substantial maturation and stabilization during child development period (Röder et al., 2021; Sen et al., 2022). Unlike CB individuals, who lack visual experience from birth, LB individuals have experienced a period of functional vision before blindness onset, which may contribute to relatively greater temporal dynamics of functional organization in higher-order brain networks (Guerreiro et al., 2022; Qin et al., 2015). This was broadly consistent with prior findings that indicated importance of developmental visual experience for executive functional specialization and cross-modal plasticity in blindness (Amadeo et al., 2019; Collignon et al., 2013; Koba et al., 2025). Thus, our findings highlight FPN-related temporal dynamics associated with blindness-onset history, which providing neural evidences for further investigation of the developmental influences on brain plasticity of high-order network (Fine & Park, 2018).

Both blind groups exhibited decreased occurrence and resilience of network state 4, characterized by distributed co-activation involving somatosensory, limbic, visual and dorsal attention related regions. This state encompasses several systems implicated in multisensory processing, multi-modal sensory integration and visuomotor control during naturalistic behavior(Scheliga et al., 2023). Its reduced temporal prominence in blind subjects suggests that possible diminished spontaneous connectivity and lesser distributed co-activation configuration during rest. Present findings was accordance with recent FC studies that blind individuals exhibited significantly lower coupling and increased functional distance between visual and somatomotor regions (Burton et al., 2014; Jiang et al., 2015; Y. Liu et al., 2007; Yu et al., 2008), which indicated changes in functional organization of multi-sensory systems as lack normal sight(Guerreiro et al., 2021; Röder et al., 2021). Beside FC dysregulation of this distributed multi-sensory network, dFN studies have revealed less dynamic integration among visual network and SMN in blinds (Pedersini et al., 2024b; Pelland et al., 2017). Our finding complemented the result by showing reduced temporal occupancy and persistence of a distributed sensory integration network at frame-wise level. Together, these consistent with broader experience-dependent modifications in the intrinsic organization of sensory-related networks following visual deprivation and may imply potential cross-modal brain plastic organizations in blindness (Tian et al., 2026).

Conversely, both CB and LB groups exhibited elevated occurrence fraction, number of entries and resilience of state 6, which predominantly involved the visual network. The heighten temporal prominence of visual network-related co-activation configuration may represent an important altered feature of intrinsic brain network organization associated with visual deprivation, and highlighted the possible compensatory brain spontaneous activity of visual systems during rest-state (Castaldi et al., 2020; X. Wang et al., 2015). These findings converged with lots of fMRI literatures reporting overactivation, increased functional activity including regional homogeneity, enhanced intra-network FC within the visual cortex in the blinds (Heine et al., 2015; C. Liu et al., 2011; D. Wang et al., 2014; Zhou et al., 2019). Our results consistent with recent dFN studies that revealed increased temporal dynamics of visual network (X. Huang et al., 2020; Ji et al., 2023; Pedersini et al., 2024a), as well as longitudinal evidence showing that highly stable FC patterns within the visual cortex in blind individuals (Amaral et al., 2024), which further indicated experience-dependent changes in the intrinsic temporal organization of visual network and extend it to frame-wise dynamic level. Together, these suggested that enhanced temporal dynamics of visual network may reflects adaptive plasticity associated with prolonged visual deprivation, which compatible with the cognitively pluripotent cortex hypothesis(Bedny, 2017).

Furthermore, increased dynamic dominance and entry frequency of visual network state were positively related with blindness duration in LB individuals, suggesting that temporal prominence of visual network activity may be related to the history of visual deprivation following a period of functional vision. Prior studies have demonstrated associations between blindness-related characteristics and organization of occipital regions (Collignon et al., 2013; C. Liu et al., 2023), with FC alternations in visual network in late blind subjects were related to duration period and experience (Qin et al., 2015; Röder et al., 2021). Our results extend these observations to the temporal characteristics of recurring whole-brain co-activation states, suggesting that blindness duration may be relevant to individual differences in intrinsic visual network dynamics. In the context of empirical work of experience-dependent brain plasticity, these findings further implicated that prolonged visual deprivation influences the temporal organization of spontaneous visual network activity(Bavelier & Neville, 2002), consistent with evidence that functional organization of visual regions can be modified by sensory experience and deprivation, even after periods of typical visual development (Makin & Krakauer, 2023). Taken together, the revealed shared and distinct alternation in intrinsic brain network dynamics observed across the three groups provide a complementary perspective on the functional organization of resting-state brain activity with different histories of visual experience, and it offer further insights into the neural underpinnings the brain plasticity following visual deprivation at different developmental stages.

Several limitations of this study should be acknowledged. First, the sample size was relatively modest, particular for comparison between CB and LB. Although the present findings provide the evidence of considerable group differences, future studies with larger and more balanced samples are needed to establish their generalizability and reproducibility. Second, heterogeneity in the etiology of blindness, age at onset, and duration of visual deprivation, particularly within the LB group, which could introduce subtle variances in brain network difference, it should be should be more systematically examined in larger samples. Third, the optimal clustering number of network states emerging from the current study differed from some prior studies, discrepancy may be attributable to the differences in acquisition parameters and preprocessing methods. Furthermore, integrating of multiple dFN methodological approaches could help to verify our findings and provide insight of meaningful dimensions of dynamic brain network (Iraji et al., 2021). Fourth, the present study did not include direct behavioral assessments of executive control, multisensory integration, the functional implications of observed brain network dynamics remain uncertain. Finally, the cross-sectional design limits causal and developmental interpretations of the observed group differences and correlations with blindness duration. Although previous longitudinal studies have confirmed the stability of certain functional network characteristics in blindness(Amaral et al., 2024). Longitudinal investigations, particularly those tracking individuals after the onset of acquired blindness, would be valuable to establish the causal sequence evolve with visual deprivation.

## Conclusion

Using whole-brain CAP analysis, this study revealed shared and distinct in temporal organization of resting-state brain network in totally congenital and late-onset blindness. Compared with SCs, both blind groups exhibited decreased dominance of the FPN state and distributed multi-sensory network state, suggesting attenuated intrinsic dynamics of executive control-related and multi-modal sensory integration systems. Notably, the more pronounced reduction in FPN state dynamics in CB than in LB individuals highlights the potential importance of early visual experience in shaping the temporal organization of higher-order brain networks. Conversely, both blind groups showed increased dominance and persistence of visual network state, with its temporal dynamics positively associated with blindness duration in LB individuals. It may reflect experience-dependent brain plasticity and potentially adaptive changes in intrinsic visual network organization following prolonged visual deprivation. Collectively, our findings provide new insights into the dynamic functional organization of large-scale brain networks and its potential relationship with brain plasticity associated with visual deprivation at different developmental stages.

## Funding Statement

This work was supported by the grants from the Brain Science and Brain-like Intelligence Technology-National Science and Technology Major Project (Grant No.2021ZD0203804 for JC), National Natural Science Foundation of China (Grant No.32601919 for CL); Scientific Research Foundation of Hunan Provincial Education Bureau (No.24B0058 for CL).

## Acknowledgments

We extend our sincere gratitude to all the participants of this research.

## Declaration of competing interest

The authors declare no potential conflicts of interest with respect to the research, authorship, and/or publication of this article.

## Supplementary Results

**Figure S1.**
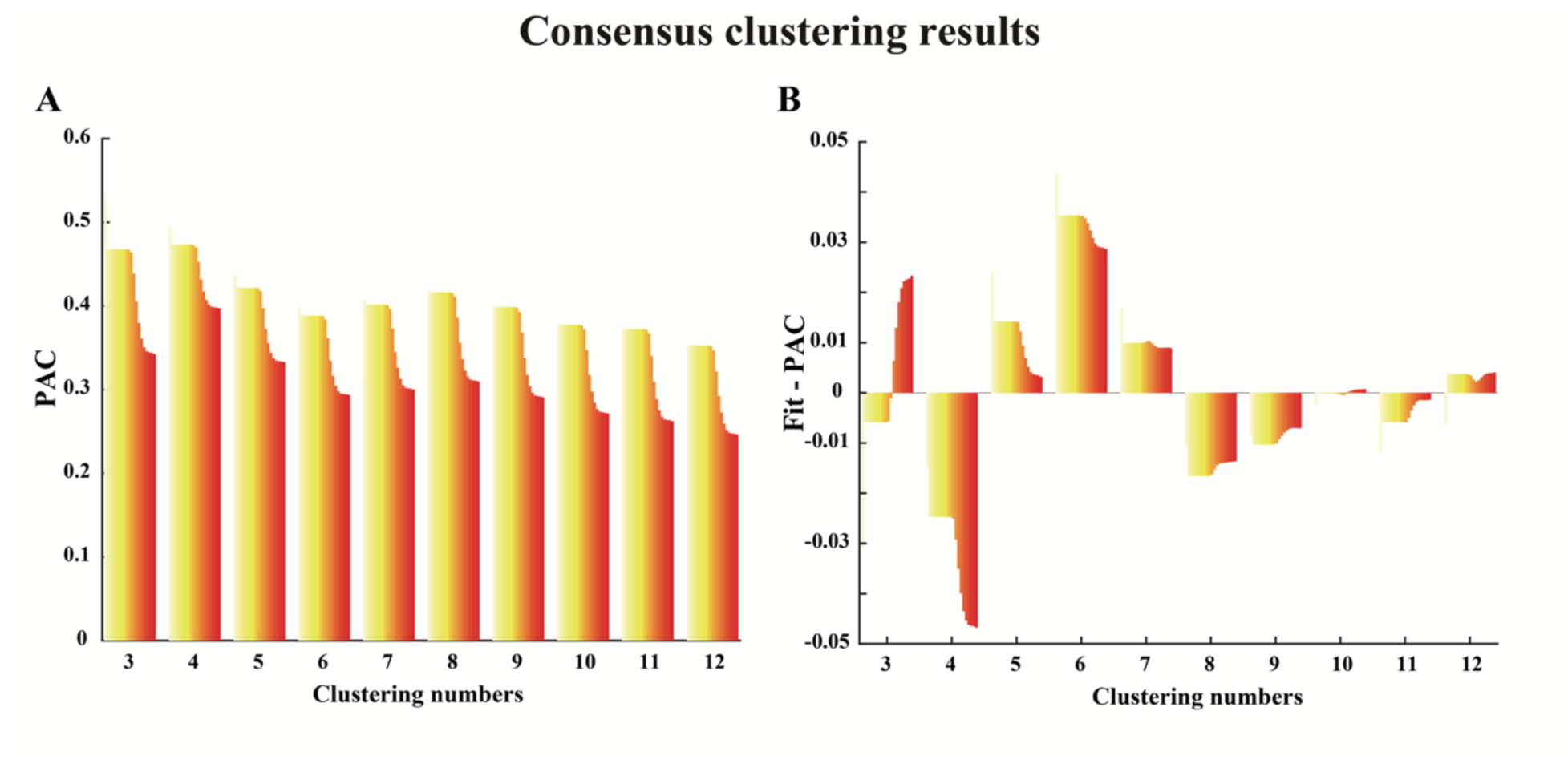
Consensus clustering results for best cluster number selection of k-means clustering. Consensus clustering run in all participants data across 20 folds from 2-12 clusters using a randomly selected subsample of 80% of the data. The PAC (proportion of ambiguously clustered pairs) were obtained with increasingly lower range of defined threshold consensus values (color-coded from yellow to red), a lower PAC value highlights more robust clustering across folds (Fig. S1A). PAC values often exhibit an exponentially decreasing pattern with increasing cluster number, then a decreasing exponential was fitted to capture the overall tendency of PAC along with cluster number. Differences between fitted value and the actual value are depicted below; higher positive difference means PAC of candidate *k* lower than the global exponentially decreasing trend, which indicated the considered k is optimal in the context of the overall behavior (Fig. S1B). As described in a previous study, two clusters is sparse to represent the dictionary of network patterns (Chen et al., 2015; Liu and Duyn, 2013) ; accordingly, the PAC value shown and fitting were started from k=3. Based on consensus clustering and fitting results of whole datasets, clusters number of 5 clearly stood out as stability optimum.

**Figure S2.**
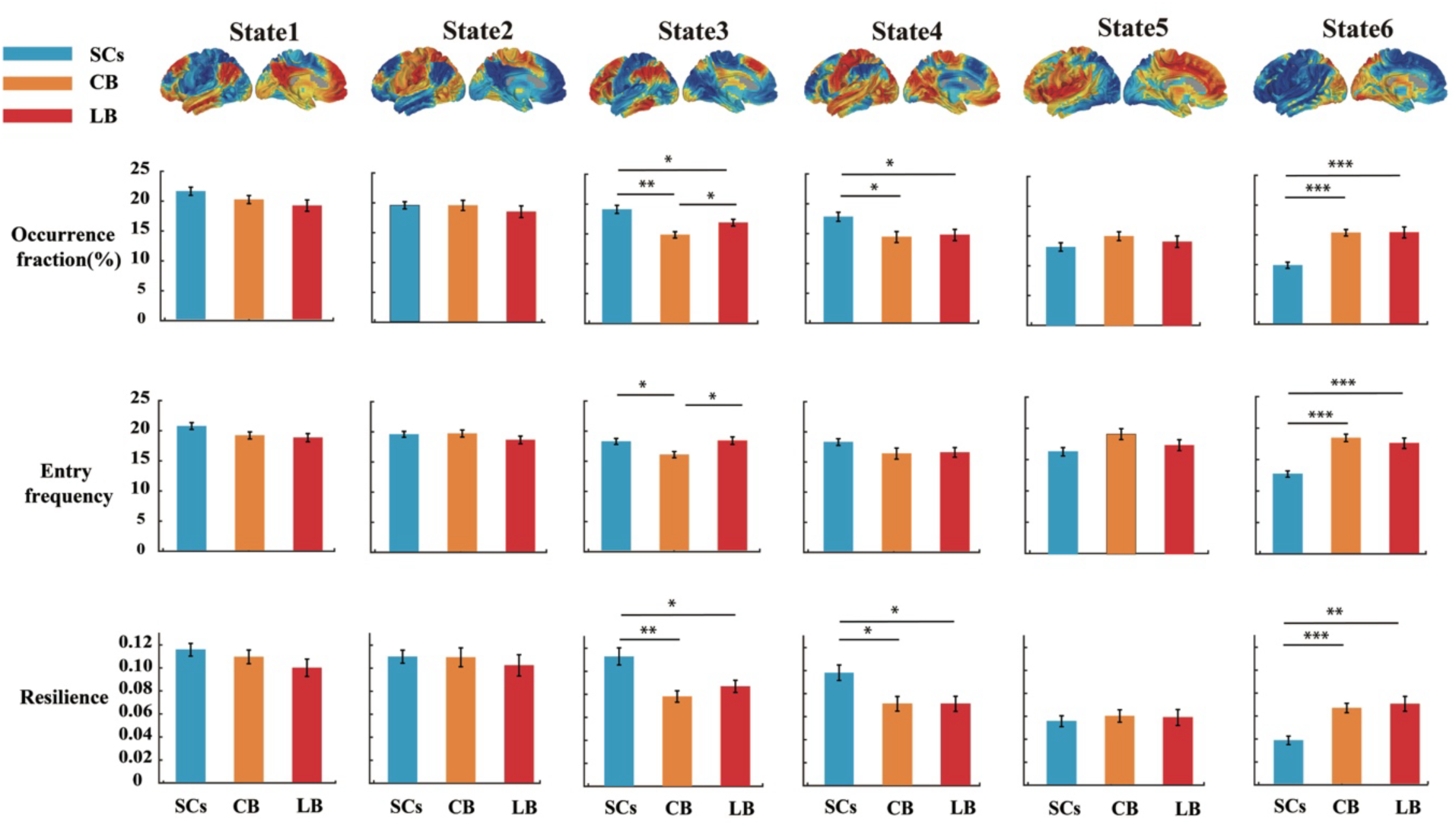
Dynamic metrics properties of occurrence fraction, entry frequency and resilience in six CAP states among SCs, CB, LB groups. Each of network states identified via CAP analysis with a clustering solution of k=6. SCs, sighted controls; CB, congenitally blind subjects; LB, late-onset blind subjects; Error bars indicate standard errors of the means. post t-tests were performed after ANCOVA reach significance, all statistical analysis were conducted controlling sex, age, motion FD covariates. \**p* < 0.05, \*\**p* < 0.01, \*\*\**p* < 0.001 indicated post t-tests with false discovery rate correction.

**Figure S3.**
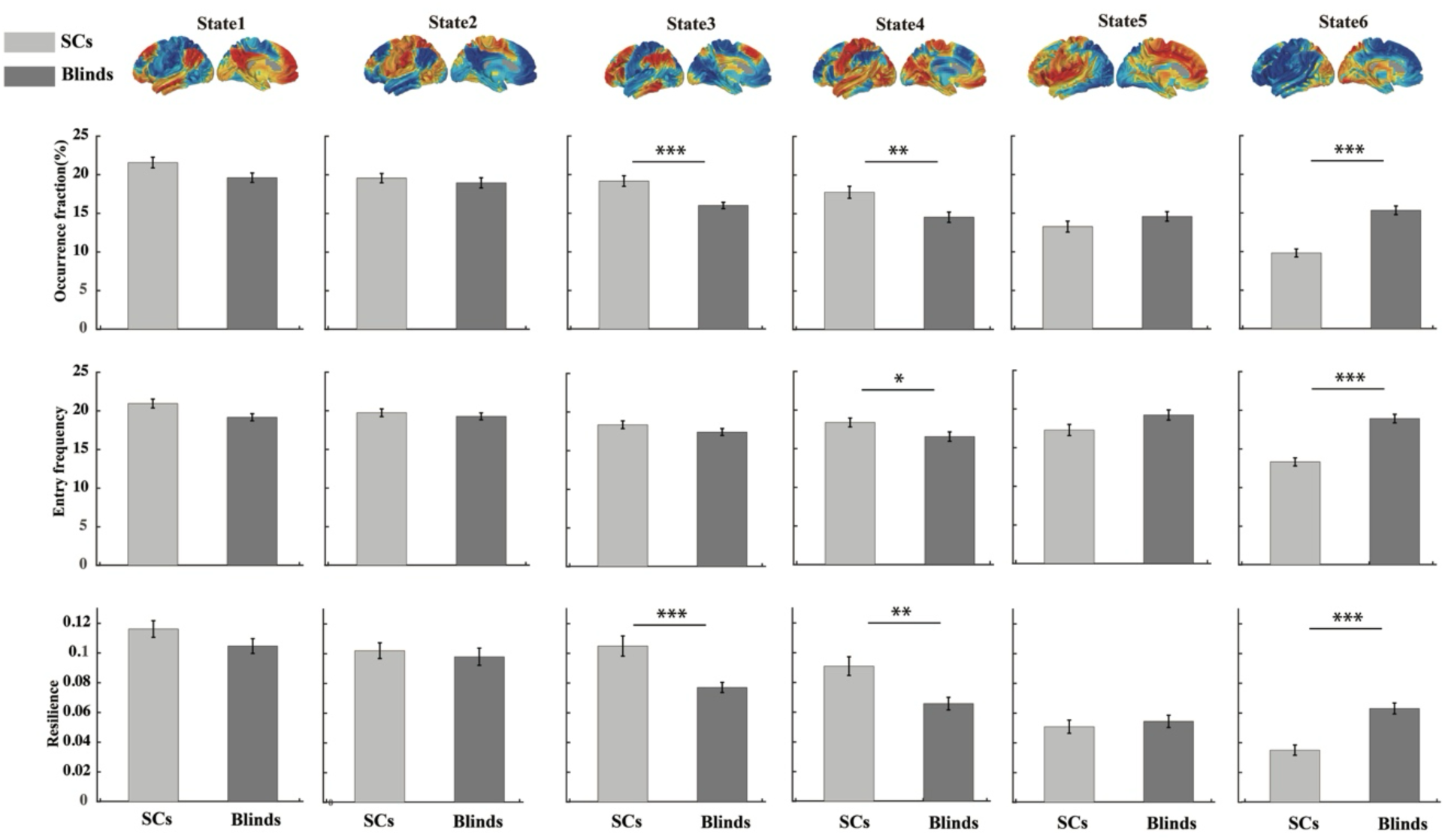
Dynamic metrics properties of occurrence fraction, entry frequency and resilience in all CAP states among SCs, Blinds (CB+LB) groups. Each of network states identified via CAP analysis with a clustering solution of k=6. SCs, sighted controls; Error bars indicate standard errors of the means. post t-tests were performed after ANCOVA reach significance, all statistical analysis were conducted controlling sex, age, motion FD covariates. \*\**p* < 0.01, \*\*\**p* < 0.001 indicated post t-tests with false discovery rate correction.

**Table S1.**
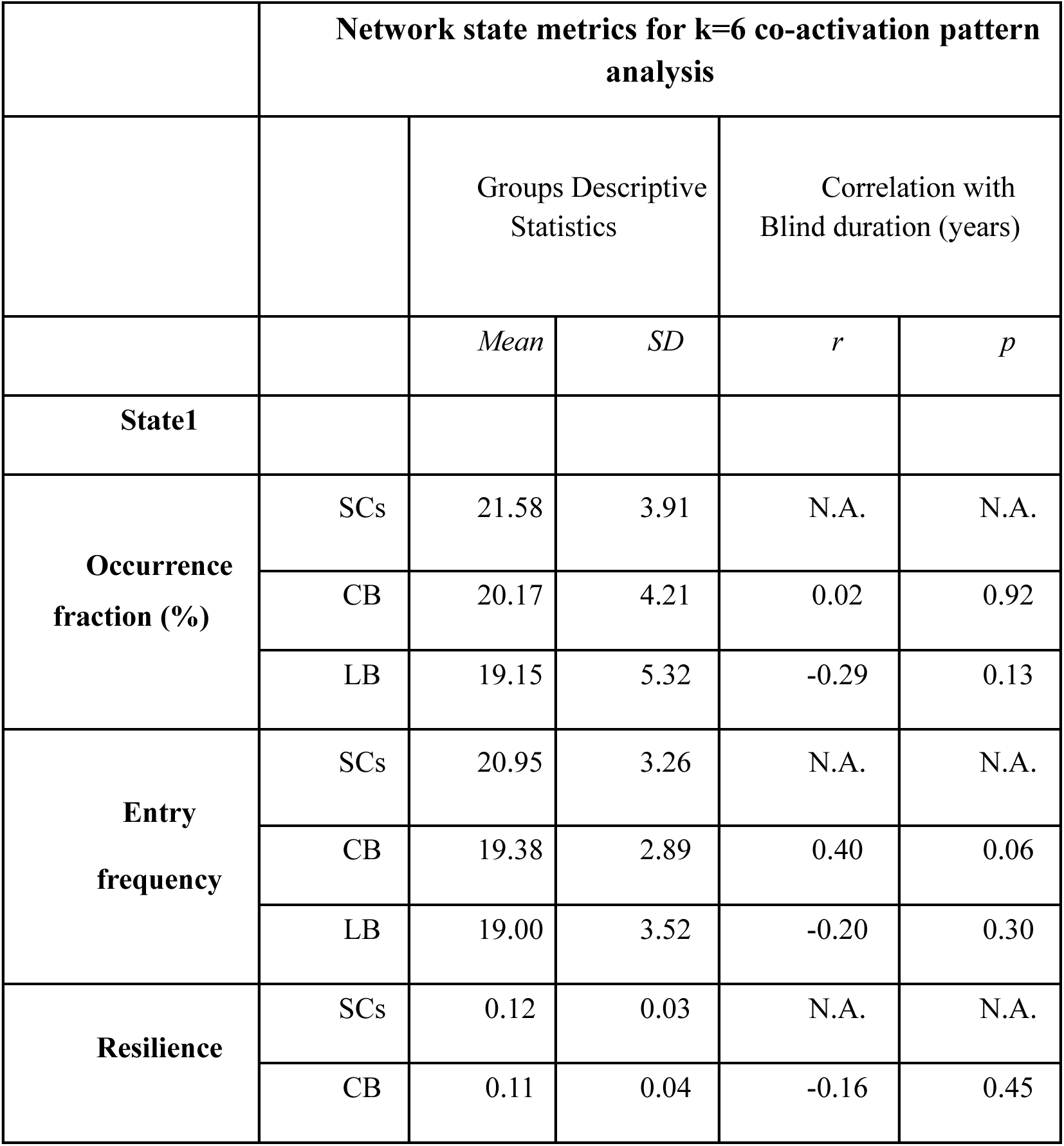
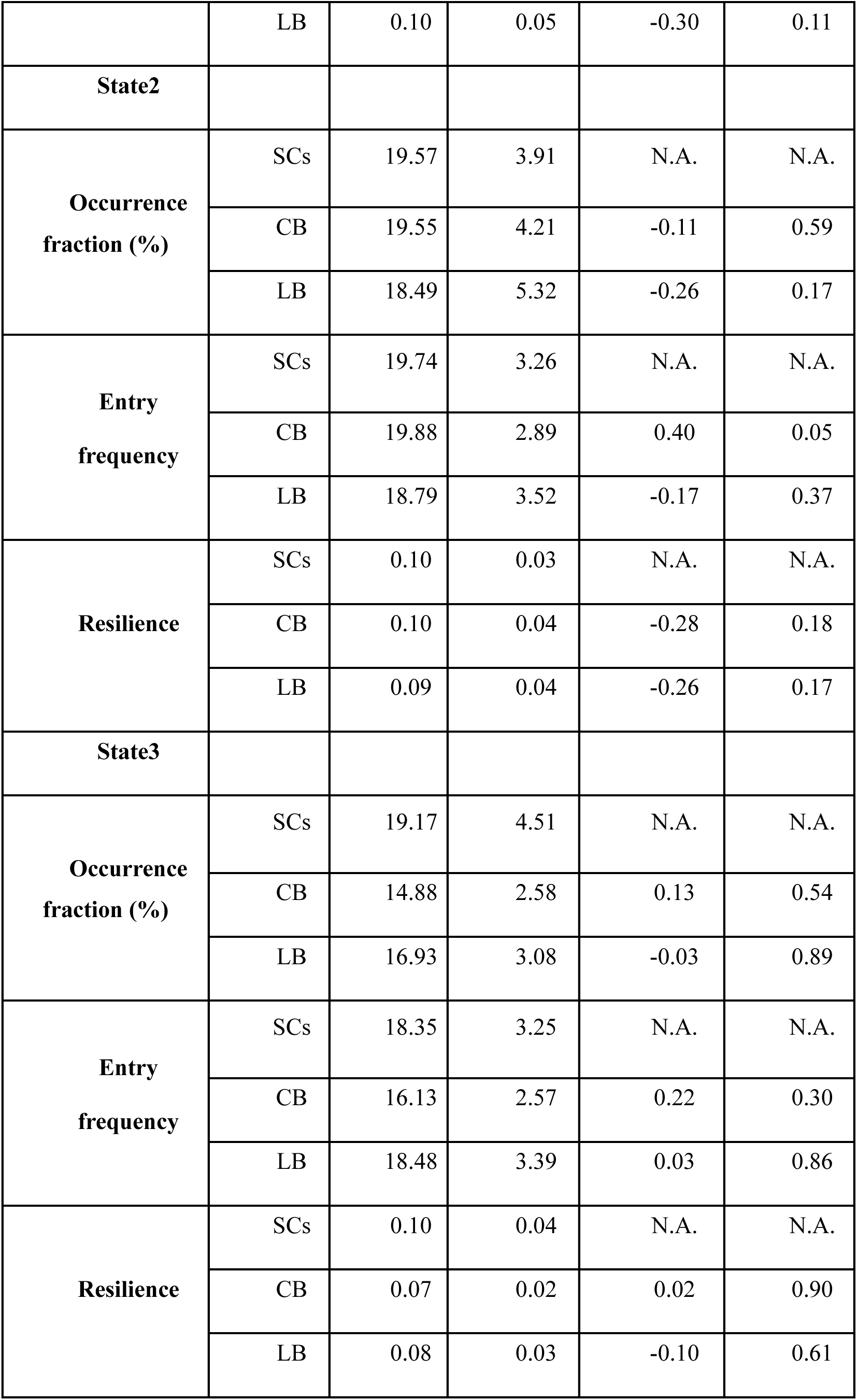
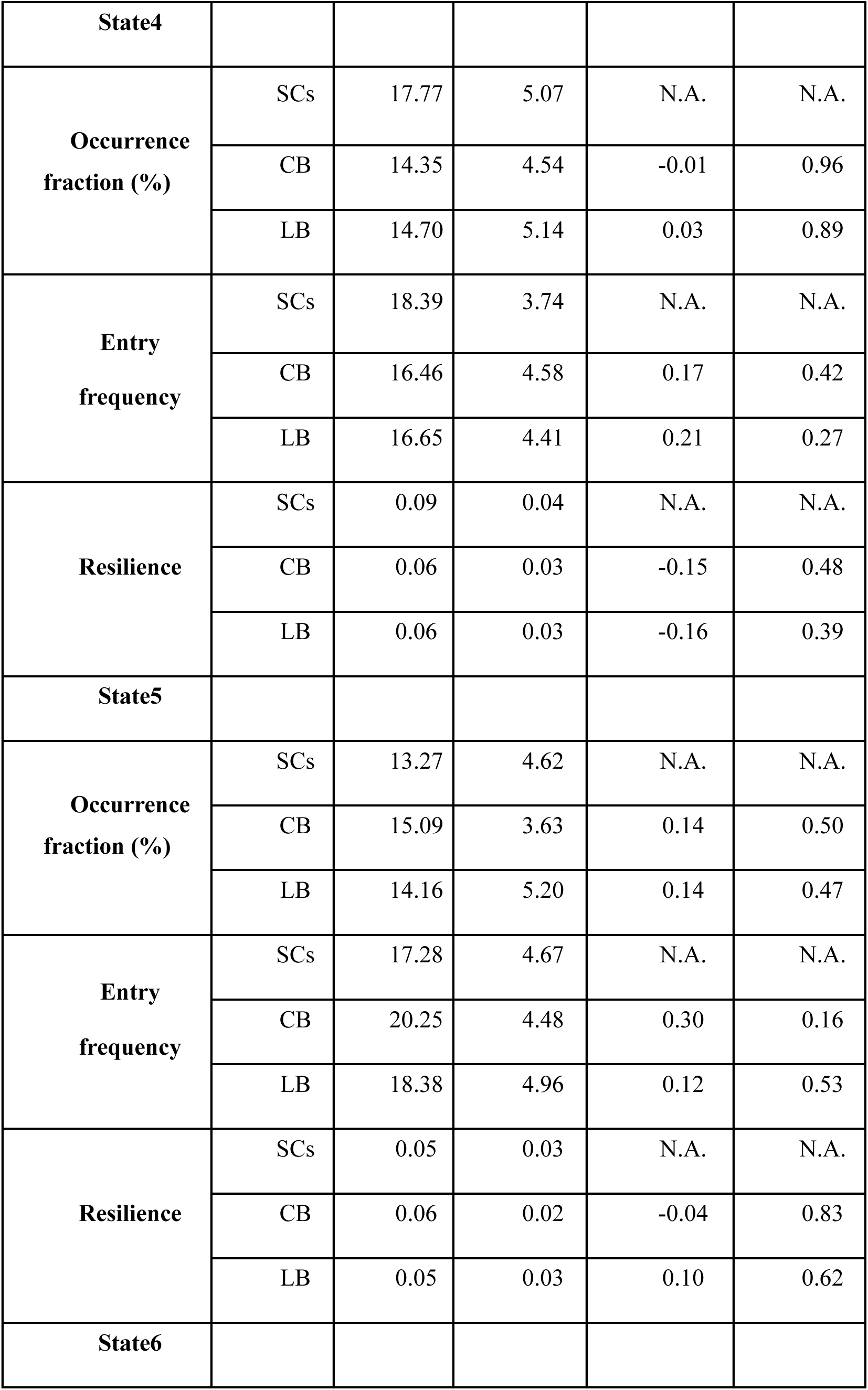
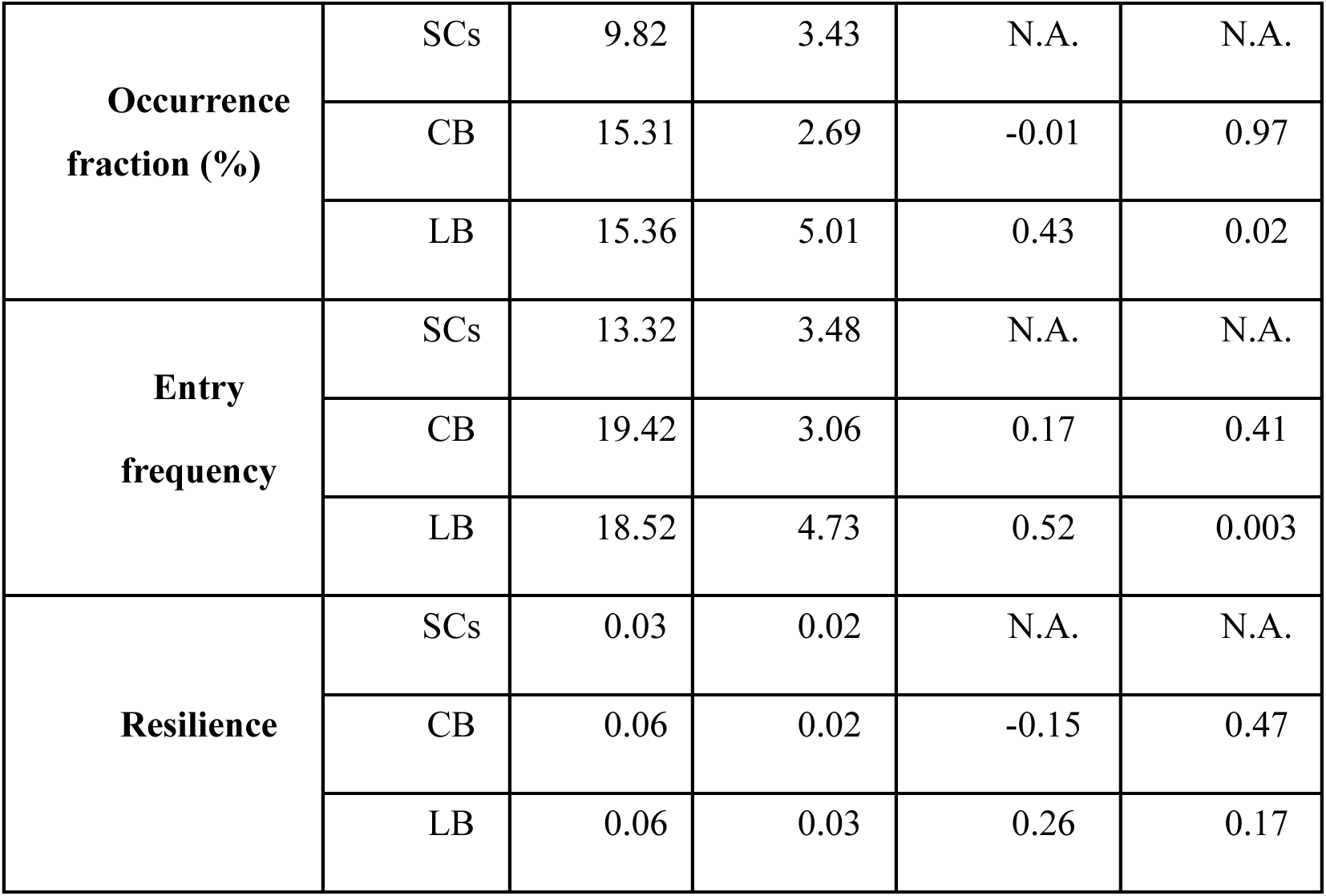
Dynamic metrics report of occurrence fraction, entry frequency, resilience in all CAP network states across SCs, CB, LB groups. Network states were identified via CAP analysis with a clustering solution of k=6. Reported are average (and standard deviation [SD] in); and partial correlations between blind duration (in years), and dynamic network metrics respectively, controlling for age, sex, and motion FD covariates. *Notes:* SCs, sighted controls; CB, congenitally blind subjects; LB, late-onset blind subjects. Occurrence fraction(%), fraction of the retained frames assigned to each cluster; Entry frequency, total number of switches between brain states across the scan; Resilience, the likelihood to remain in the same cluster from time t to t+1.

## Notes

### Competing Interest Statement

The authors have declared no competing interest.

